# First evidence of *Rickettsia aeschlimannii* in exotic *Hyalomma rufipes* ticks in Denmark

**DOI:** 10.64898/2026.12.02.770786

**Authors:** Marta Canuti, Lene Jung Kjær, Joost TP Verhoeven, Mita Eva Sengupta, Kasper Thorup, Anna-Sofie Stensgaard, René Bødker

## Abstract

*Hyalomma* ticks, naturally distributed in parts of Asia, Africa, and southern Europe, have been detected in Northern Europe for decades as immature stages on migratory birds. Recently, however, adults have occasionally been reported in Northern countries, raising concerns about local moulting due to warming climatic conditions. This may result in the emergence of pathogens, including zoonotic *Rickettsia* bacteria. In this study, we identified and molecularly typed four *Hyalomma rufipes* nymphs on migratory birds (*Phoenicurus phoenicurus*) on Christiansø island (spring 2022), one adult *Hyalomma marginatum* on one horse from Zealand (2023), and one adult *Hyalomma rufipes* on a horse on Funen (2026), Denmark. These were molecularly screened for *Rickettsia* spp., and two *Hyalomma rufipes* ticks, one nymph and one adult, tested positive for *Rickettsia aeschlimannii*, as confirmed by phylogenetic analysis. This is the first report of this zoonotic pathogen in exotic, and likely bird-imported, *Hyalomma* ticks in Denmark, including an adult tick that may have moulted to adult locally. This highlights how climate-change-associated milder temperatures might favor the establishment of previously absent vectors and diseases after bird-mediated introductions. Additional tick and arbopathogen surveillance are thus recommended to investigate whether *Hyalomma* tick-introduced diseases can infect endemic invertebrate host species and spread through local vectors (e.g., *Ixodes* ticks).

## Introduction

*Rickettsia* is a genus of obligate intracellular arthropod-borne (mostly tick-borne) Gram-negative bacteria within the Rickettsiaceae (order Rickettsiales). The largest and most studied group within *Rickettsia* is the spotted fever group (SFG), which includes several zoonotic species capable of causing disease in animals, including humans (Lhokaew et al. 2026). Rodents and domestic animals such as dogs or cattle function as amplifying and reservoir vertebrate hosts. Symptoms in humans can include a dark scab (eschar) at the site of the vector bite, fever, headache, rash, and muscle aches (Petri and Tesini 2026). Some *Rickettsia* species are considered emerging pathogens (Parola et al. 2005, 2008).

Various tick species can serve as vectors for *Rickettsia* spp., including species in the genus *Hyalomma*, encompassing active hunting hard-bodied ticks. Generally, adult *Hyalomma* ticks colonize larger animals, such as ungulates, while immatures (i.e., larvae and nymphs) are commonly found on smaller animals (rodents, rabbits, and birds) (Spengler and Estrada-Peña 2018; Zhou et al. 2026). Although *Hyalomma* ticks are naturally distributed in parts of Asia, Africa, and southern Europe, they have been detected in northern Europe for decades, usually as immature stages on migratory birds (Celina and Černý 2025). Thus, their presence in the region is not new. More recent, however, is the occasional detection of adult *Hyalomma* ticks on horses, cattle, and humans in several Northern European countries, including Denmark (Grandi et al. 2020; Bødker et al. 2019; Kjær et al. 2025). These sporadic records are believed to result from bird-mediated introductions, as warmer conditions may allow some imported immature ticks to moult and develop into adults locally (Parvage et al. 2025). Indeed, Nordic conditions are generally considered unfavorable for *Hyalomma* to complete its life cycle (Estrada-Peña 2023), although longer, drier and warmer summers could make local moulting more likely. This is supported by the high numbers reported at the end of the record-warm, dry summer 2018, when three *Hyalomma* ticks were submitted to our laboratory (Chitimia-Dobler et al. 2019; Kjær et al. 2025; Grandi et al. 2020).

As the introduction of *Hyalomma* ticks may relate to the emergence of pathogens in new areas (Parvage et al. 2025), and since SFG rickettsiae are frequently found in *Hyalomma* ticks (Parola et al. 2008), we investigated six *Hyalomma* specimens we recently identified in Denmark for the presence of these pathogens.

## Materials and Methods

Six *Hyalomma* ticks were included in this study (Table 1). Four nymphs were collected in the spring of 2022 from two common redstarts (*Phoenicurus phoenicurus*), trapped during standard ringing operations by the Christiansøs Naturvidenskabelige Feltstation, on the Island of Christiansø, located below the southern part of Sweden. Birds were trapped with a license from Copenhagen Bird Ringing Centre, with permission from the Danish Nature Agency (J.nr. SN 302-009). One adult tick collected from the groin area of a horse (*Equus ferus caballus*) from Zealand in July 2023 was submitted to the large animal clinic of the University of Copenhagen. One adult tick collected from a non-travelling horse in Funen in September 2026 was sent to us by the horse owner. Species determination was performed by sequencing a portion (728 bp) of the Cytochrome c oxidase subunit I (COI) gene and comparing the obtained sequence to those in the BOLD reference database (Ratnasingham et al. 2024) and confirmed by phylogenetic analysis as described below.

**Table 1.** Tick samples included in this study and positivity to *Rickettsia sp.* molecular detection.

| **Sample ID** | **Tick species** | **Stage** | **Host** | **Location** | **Year** | **PCR<sup>1</sup>** |
|---|---|---|---|---|---|---|
| WA103 | *Hyalomma rufipes* | Nymph | Common redstart 1 | Christiansø | 2022 | Pos |
| WA112 | *Hyalomma rufipes* | Nymph | Common redstart 2 | Christiansø | 2022 | Neg |
| WA113 | *Hyalomma rufipes* | Nymph | Common redstart 2 | Christiansø | 2022 | Neg |
| WA114 | *Hyalomma rufipes* | Nymph | Common redstart 2 | Christiansø | 2022 | Neg |
| WA130 | *Hyalomma marginatum* | Adult | Horse 1 | Zealand | 2023 | Neg |
| WA131 | *Hyalomma rufipes* | Adult | Horse 2 | Funen | 2026 | Pos |

<sup>1</sup>Results of *Rickettsia* spp. PCRs

Ticks were sectioned longitudinally, and DNA was isolated separately from tick halves with the DNA Blood and Tissue kit (Qiagen). Each half-tick was placed in a 2 mL tube containing bashing beads (ZR BashingBead Lysis Tubes, 0.1 & 2.0 mm, Zymo Research), and 250 µL of buffer ATL was added. Each tube was subjected to bead beating (30 Hz for 1 minute), and DNA isolation was performed according to the manufacturer’s instructions but with increased amounts (25% extra) of lysis reagents. Elution was performed in 50 µL.

For tick species identification, COI amplification was achieved with the commonly used LCO1490 and HCO2198 primers (Folmer et al. 1994). *Rickettsia* spp. were detected using three primer pairs for the 16S ribosomal RNA (16S rRNA) gene (Weisburg et al. 1989), recombinase A (*rec*A) gene (Mera et al. 2009), and the alpha subunit of the adenosine triphosphate synthase gene (*atp*A) gene (Mera et al. 2009) as described in (Soares et al. 2026). All PCRs were performed with the DreamTaq PCR Master Mix (Thermo Fisher Scientific) in 25 µL volumes using 2.5 uL DNA as input, and the obtained amplicons were purified with the HighPrep PCR-DX purification beads (MAGBIO Genomics) and outsourced for Sanger sequencing. Sequences were submitted to GenBank under accession numbers QB379206-QB379211 (COI), QB379268-QB379269 (16S), and QB424409-QB424412 (rickettsial protein-coding genes).

Quality and primer-trimmed sequences were used for a BLAST (non-redundant sequence nucleotide database) search to identify the closest relatives, and multiple sequence alignments with reference sequences from GenBank were performed using MAFFT (Katoh and Standley 2013). The *atp*A and *rec*A alignments were then concatenated. Alignments were used for maximum-likelihood phylogenetic analyses with IQ-TREE3 (Wong et al. 2025) using the best-fitting model for genetic distance estimation (Kalyaanamoorthy et al. 2017). For the tree based on the concatenated alignment, a partition model was used (Chernomor et al. 2016), and different models were applied to each partition. Branch robustness was assessed through the Shimodaira-Hasegawa-like approximate likelihood ratio test (SH-aLRT) (Guindon et al. 2010) and ultrafast bootstrapping (1000 replicates) (Hoang et al. 2018). Analyses and figure annotations were performed within the framework of Stranded (VerCan ApS) (www.strandedapp.eu).

## Results

Two *Hyalomma rufipes* COI sequence variants (99.5% identical to each other) were found in our study (Figure 1). The COI sequence from the common redstart 1 tick was identical to the one collected from horse 2 and to tick sequences from African cattle (Malawi) and camel (Kenya) found in GenBank. Conversely, the COI sequences from three ticks from common redstart 2 were 100% identical to each other, and their closest relatives in GenBank (99.9% identity) were sequences originating from ticks from various passeriformes (genera *Anthus, Motacilla, Acrocephalus, Curruca, Erithacus, Phoenicurus*) identified on the east coast of Spain (Carrera-Faja et al. 2026) and from Ethiopian camels (Rees et al. 2003). Finally, the COI sequence of the tick from Horse 1 was classified as *H. marginatum*, and it was 100% identical to GenBank sequences found in domestic animals (horses, cows, pigs, and dogs) in various European and African countries (Tunisia, The Netherlands, Spain, France, Hungary, Italy, Algeria, and Morocco) (Földvári et al. 2022; Giupponi et al. 2025; Uiterwijk et al. 2021).

**Figure 1.**
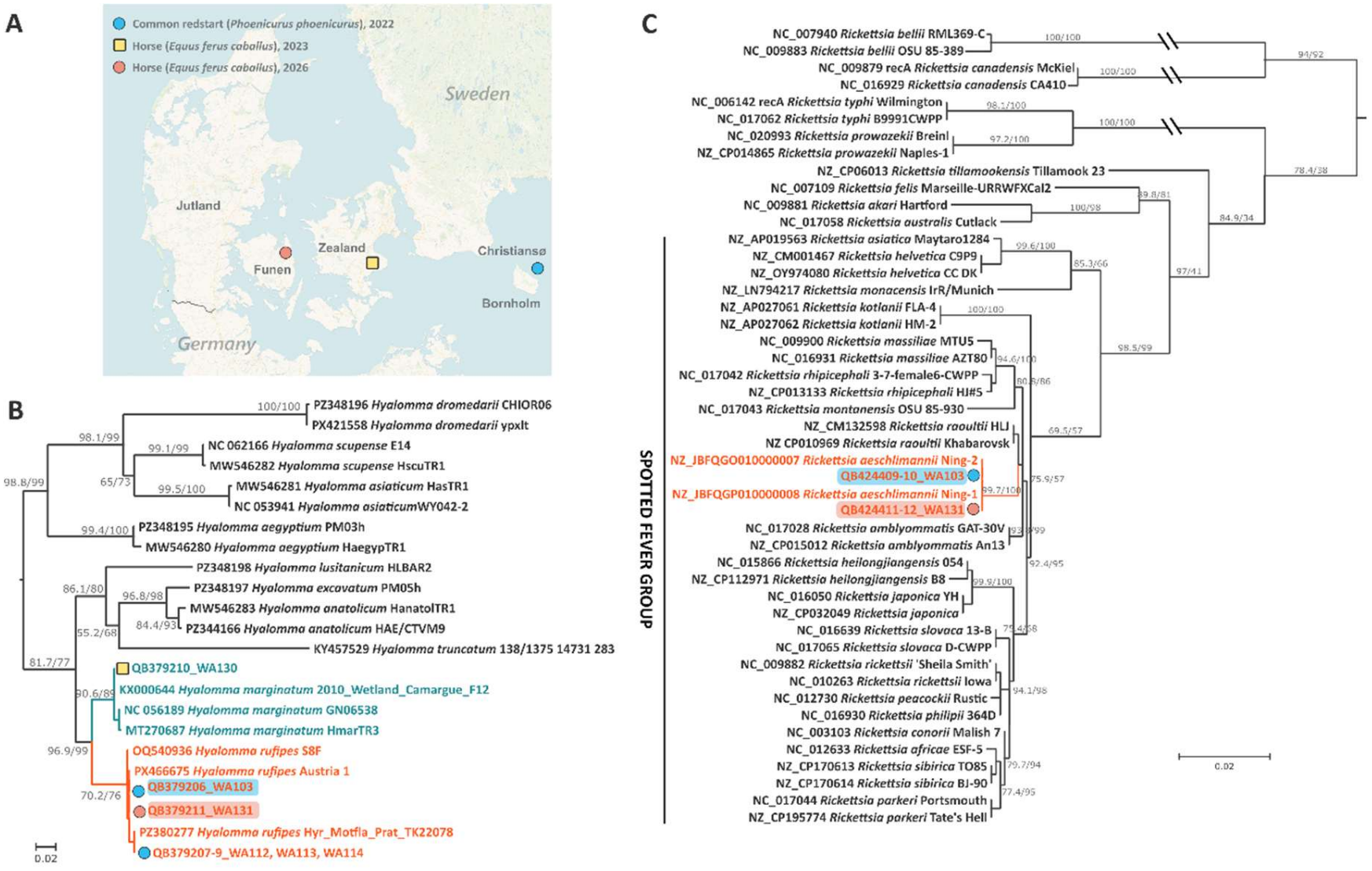
*Detection of* Hyalomma spp. *and* Rickettsia aeschlimannii *in Denmark. A) Map of Denmark with the locations where the ticks used in this study were found, as indicated by the colored shapes*. *The different Danish regions and islands are labelled. B) Phylogenetic analysis of the tick COI sequences identified in this study with representative sequences from various* Hyalomma *tick species. C). Phylogenetic analysis of concatenated* rec*A* and atp*A* Rickettsia *spp. sequences identified in this study with representative members of the genus. The phylogenetic trees were built with IQ-TREE3 using the best-fit model for distance estimates (COI: TIM2+F+I+R2*, rec*A: TIM2+F+I+G4*, atp*A: GTR+F+G4). For* Rickettsia, *a partition model was used. Branch robustness was assessed through SH-aLRT and ultrafast bootstrapping (1000 replicates). Analyses and figure annotations were performed within the framework of Stranded (VerCan ApS)*.

After screening for *Rickettsia* spp., one *Hyalomma rufipes* from Common redstart 1 (2022) and one *H. rufipes* from horse 2 (2026) tested positive for all three PCR targets. All sequences from the two positive ticks were 100% identical, despite of having been detected in different years, on different hosts, and in different locations, and were classified as *Rickettsia aeschlimannii* (Figure 1). The obtained *rec*A sequences were 100% identical to sequences previously identified in *Rhipicephalus sanguineus* and *H. anatolicum* from Lebanon (Fernández de Mera et al. 2018); atpA sequences were 99.9% identical to sequences found in Ixodidae ticks from Spain; and the 16S sequences were 100% identical to sequences from *R. sanguineus* and *H. anatolicum* from Lebanon (Fernández de Mera et al. 2018), *H. marginatum*,

*R. bursa, Dermacentor reticulatus, R. sanguineus* from Russia, *H. excavatum* from Turkey (Ji et al. 2022), *H. lusitanicum* from Morocco, and *H. rufipes* and *H. marginatum* from Spain. Nonetheless, it is important to note that, for *rec*A and *atp*A, the identified closest relatives were also the only *R. aeschlimannii* sequences in the non-redundant nucleotide sequence database of GenBank.

## Discussion

Through passive surveillance and sample collections from other studies (i.e., ARBO-WATCH, PREPARE4VBD, EUPAHW), we identified 6 individual *Hyalomma* ticks in Denmark among those collected in 2022-2026. In particular, four *H. rufipes* nymphs were found on two common redstarts on Christiansø island. This island is a hotspot for migratory birds with many stopping over during spring and autumn while travelling between breeding and winter ranges (The Danish Bird Migration Atlas; Christiansø Søfæstning). Redstarts breeding in Scandinavia winter in West Africa and stopover in the Western Mediterranean area when travelling to the breeding grounds in spring. Redstarts breeding in Denmark spend on average 13 days at a Mediterranean site and 4 days at a Central European site, with a median of 20 days from departing West Africa to arriving on the breeding grounds (Kristensen et al. 2013). As *H. rufipes* includes two-host ticks that can stay on their first host for over 20 days (Chen et al. 2012), we speculate that the ticks were most likely picked up by the birds either in West Africa or en route and then imported to Denmark as nymphs. This is also confirmed by the BLAST results, placing these ticks close to those found on African ungulates and Southern European birds. Also, bird-mediated tick import from southern to northern countries has previously been observed (Zhou et al. 2026; Grandi et al. 2020).

We also investigated two adult ticks within this genus, one *Hyalomma rufipes* and one *Hyalomma marginatum*, found on horses. While the *H. rufipes* was closely related to other ticks found in Christiansø and African ungulates, the *H. marginatum* was genetically more similar to ticks identified across Europe and Northern Africa. We need to keep in mind, however, that *H. marginatum* is more commonly reported and studied; thus, our findings might be partially skewed by data availability. Nonetheless, since one of the ticks was detected on a non-travelling horse, our results show that, in isolated cases, ticks in this genus may be capable of moulting to adults in Denmark (Chen et al. 2012; Hansford et al. 2019), unless other unknown import mechanisms are involved. While the first report of an adult *Hyalomma* tick (*H. marginatum*) in Denmark is from 1939 on Bornholm (Johnsen 1943; Grandi et al. 2020; Carrera-Faja et al. 2026), detections, although sporadic, have become more frequent since the warm and dry summer of 2018, when two *Hyalomma* ticks were reported on two horses (Bødker et al. 2019). This culminated with one *Hyalomma* tick noted crawling on a human in 2019 and the first human bite registered on the island of Bornholm in 2024 (Hunter 2024; Bødker et al. 2020).

Two *Hyalomma rufipes* tested positive for *Rickettsia aeschlimannii*. Also in this case, the obtained sequences of the 2 protein-coding genes matched those of bacterial strains identified in ticks from Africa and Southern Europe. Interestingly, although they were from different locations (Christiansø and Funen), hosts (common redstart and horse), and years (2022 and 2026), the partial sequences of the two ticks and of their colonizing bacteria were 100% identical, maybe indicating a common origin. *Rickettsia aeschlimannii*, identified for the first time in Morocco in 1997 (Beati et al. 1997), is widespread in the Mediterranean region, where it is known to be responsible for Mediterranean spotted fever (MSF). While this zoonotic pathogen may cause severe disease, it is rarely detected in humans in Europe (Portillo et al. 2015), although it may be underreported. *R. aeschlimannii* is considered an emerging pathogen as its geographic range has recently expanded through southern Europe, Africa, and Asia (Wang et al. 2025). These bacteria have also been detected in Northern Europe, including Poland (Koczwarska et al. 2023), the Netherlands (Uiterwijk et al. 2021), Germany (Rumer et al. 2011), and Sweden (Grandi et al. 2020). In Sweden, *R. aeschlimannii* was found in *Hyalomma rufipes* and *H. marginatum* from ungulates and humans, and cases were also likely linked to migratory birds. However, to more precisely identify epidemiological links and introduction routes, rickettsial full-genome sequencing is recommended.

In conclusion, we report here the first detection of *Rickettsia aeschlimannii* in two *Hyalomma* ticks imported into Denmark, including one adult tick that may have completed its nymph-to-adult moult under local environmental conditions. Climate-change-associated milder temperatures or drier summer weather might favor the establishment of novel, so far only sporadically detected tick vectors in northern countries, and migratory birds have proved to be excellent in transporting infected vectors. Therefore, our findings should be followed by additional tick and arbopathogen surveillance studies to investigate whether newly *Hyalomma* tick-introduced diseases can infect endemic invertebrate host species and, from these, spread through local vectors (e.g., *Ixodes* spp. ticks).

